# A Calibrated Causal Audit of Sparse Autoencoder Features in EEG Decoders

**DOI:** 10.64898/2026.12.02.770162

**Authors:** Chao Chen, Xinxin Li

## Abstract

**Objective:** Sparse autoencoders increasingly attach physiological names to the latent features of electroencephalographic decoders, and a feature that passes semantic checks is routinely read as one the decoder uses. This article tests that inference.

**Methods:** A calibrated causal instrument was applied to three public datasets, with a shallow convolutional decoder, a per-subject sparse autoencoder over spatiotemporal tokens, and a local ablation estimator whose unit is one atom over a short time window. Each claim was bound to a gate fixed before analysis, and the instrument was validated on a paradigm whose causal feature is known in advance. A first-order score obtained from one backward pass was then compared with the measured effect.

**Results:** Semantic agreement did not predict the causal effect, with rank correlations of 0.004 and 0.0005. The first-order score did, at 0.987 and 0.987 with a minimum of 0.944. It transferred across subjects with a slope of 0.916, and it selected atom sets that moved balanced accuracy by 0.052 against 0.056 for an oracle. No reporting unit survived. Cross-seed atom identity was 0.080, the bootstrap pass rate was 0.440 against a report line of 0.70, and cross-subject maps did not transfer.

**Conclusion:** For this decoder family and ablation geometry, what transfers is the relation between a cheap score and the effect of removal, not the identity of features or their names.

**Significance:** Screening tables built on that relation are deployable, feature-level physiological claims are not, and the two must be reported as separate objects.

## 1. Introduction

Sparse autoencoders (SAEs) have become the standard instrument for decomposing the activations of a trained network into a sparse and nameable basis [1–4]. In EEG decoding the incentive to name a feature is stronger than in language modelling, because physiology supplies the vocabulary in advance. A decoder for hand motor imagery is expected to exploit a contralateral mu and beta desynchronisation. A latent whose direction points towards C4 and whose spectrum peaks in the mu band is therefore readily described as the left-hand feature, and the description is then read as a statement about the computation the decoder performs. Recent reports sharpen this question without settling it. Feature sets have been described that satisfy a convergent chain of semantic and causal criteria [5], perturbation-based names on EEG foundation models have been shown not to survive a distortion-matched control [6], and no single saliency method has been found universally faithful [7, 8]. None of these studies reports the quantity on which a deployment decision rests, namely the fraction of semantically valid features that carry the decision, and whether that fraction is related to how well those features pass the semantic battery. We ask whether a physiological description attached to a feature of a trained decoder predicts the change in that decoder’s decision when the feature is removed. The present article measures this relation and finds it indistinguishable from zero.

The objects of study are decoders with a defined decision. The estimand is the change in the decision margin when a feature’s contribution is removed, and the semantic variables are physiological predictions registered before analysis rather than names assigned after inspection. One rule governs the design. An instrument that cannot recover a known answer is not applied to an unknown one. The ablation estimator is therefore calibrated on a frequency-tagged paradigm whose causal feature is known a priori, the calibration is reported including the part in which it fails, and the same instrument is then applied to motor imagery.

Three properties of EEG data make the inference fragile. A latent may be band-specific in its firing distribution while its decoder direction acts as a spatial filter, so band agreement computed from weights and measured from input gradients need not describe the same object. Ocular activity is class-correlated by construction, and a decoder trained on the electrooculographic (EOG) channels alone reaches *κ* = 0.387 against *κ* = 0.456 for the full montage [9]. Because dictionaries are fitted per subject, a claim about which unit carries a decision is in addition a claim about a unit whose reproducibility must first be established.

The analysis uses three public datasets, BCI Competition IV-2a [10] with 9 subjects and four classes, EEGMMIDB [11, 12] with 106 of 109 subjects after structural exclusion, and a steady-state visual evoked potential (SSVEP) benchmark [13] as the known-answer paradigm. On each dataset a shallow convolutional decoder [14] is trained, a TopK SAE is fitted to its tokens with *k* = 8 and dictionary width 4096, and the effect of ablating each atom over *m* = 8 samples is measured. The semantic battery has two items, topography and frequency band, each scored on a three-level scale against a pre-registered prediction.

Three findings follow. Semantic descriptions do not predict causal effects, with rank correlations of *ρ* = 0.004 over nine subjects in 2a and 0.0005±0.035 over 106 in EEGMMIDB, and only the topography item clears its permutation floor. A first-order predictor does. One forward and one backward pass give *ρ* = 0.987 in 2a and 0.987 in EEGMMIDB, with a minimum of 0.944 over subjects. The leave-one-subject-out calibration transfers with slope 0.916, and the same score used as a set selector raises balanced accuracy by 0.052 against 0.056 for an oracle. No reporting unit survives: cross-seed atom identity is 0.080, the bootstrap pass rate is 0.440 against a report line of 0.70, and cross-subject cell maps do not correspond (0.041 against a null of −0.002).

The contribution is fourfold. First, a causal instrument for EEG decoders is calibrated against a known answer and reported with the resolution floor that limits every later statement, whereas the sanity checks of [15, 16] test one method against a null without establishing what that method can resolve (Section 4.1). Second, the semantic to causal relation is measured directly on two motor-imagery datasets, at the point where semantic audits stop, namely agreement with a predicted attribute [5, 6] (Section 4.2). Third, a first-order screen replaces an ablation sweep, since it is computed from one backward pass rather than one forward pass per candidate [17], and its transfer slope and its margin against an oracle are reported with it (Section 4.3). Fourth, the negative result about reporting units is delivered in a form that can be reused, as three named properties of a unit, three measured failures, and a dose-response analysis that measures where the limit lies (Section 4.4).

The remainder of the article is organized as follows. Section 2 positions the work within the literature on feature naming and attribution, Section 3 defines data, decoder, estimators and gates, Sections 4.1 to 4.4 report the four experiments, and Section 5 discusses what the results do and do not license. Supporting tables and the recomputation protocol appear in the supplementary material.

## 2. Related Work

### 2.1 Naming and attribution

Dictionary learning on activations was introduced as a remedy for superposition [1], and scaled training recipes now define the standard [2–4]. A feature is called *interpreted* when a human or a language model can describe the inputs that excite it [3], which is a statement about the firing distribution and not about the role of the feature in the computation. The two dissociate in practice, since a subspace can look interpretable while failing to localise the mechanism it is said to explain [18]. The semantic battery used here is deliberately of the description type, because that is how an EEG practitioner names a feature. The outcome is of the intervention type, because that is what a deployment decision depends on.

### 2.2 Semantic audits of EEG representations

The sharpest negative result for EEG foundation models is that the response of a latent to an alpha-band perturbation survives neither distortion matching nor energy normalisation, and that read-out intervention has to be treated as a separate stage [6]. Clinical work uses SAE concepts for steering and quantifies target against off-target selectivity [8], while attribution-level audits find spatial attributions more trustworthy than temporal ones [7]. Closest to the present target, [5] report features that satisfy a convergent chain of criteria on motor imagery, which is a statement about the intersection of two properties. This article reports the joint distribution of the same two properties on decoders with a defined decision, which is the setting in which a fraction is meaningful. Within this journal, convolutional and attention-based decoders define the performance frontier [19, 20] and post-hoc explanation of clinical prediction models is established practice [21]. The step taken here removes parts of a decoder rather than adding an explanation layer to it.

### 2.3 Faithfulness of feature-level claims

Deletion and insertion curves [17], the sanity checks a saliency map must pass [15], and benchmarks that compare explanation methods under a common intervention [16] all ask whether removing a component changes a decision. Exact attribution is the expensive reference against which cheap estimators are judged and is unaffordable in high dimension. Two cautions follow from this literature. The weight vector of a linear model does not encode the pattern its classifier uses [9], so a decoder direction that points at a plausible electrode is weak evidence, and saliency maps can be unreliable in ways that remain invisible without a controlled baseline. Both are treated as design constraints. Motor imagery decoding rests on event-related desynchronisation [22], exploited by spatial filtering and by convolutional networks [14]. Ocular activity is class-correlated in instructed paradigms, so a decoder can reach respectable accuracy along a non-neural pathway that is usually treated as noise rather than as a competing causal explanation. That pathway is measured here rather than assumed away.

## 3. Methods

### 3.1 Datasets and recordings

All data are public; no participants were recruited and no ethics approval was required. BCI Competition IV-2a [10] provides four-class motor imagery for 9 subjects at 250 Hz, including 3 EOG channels that support a decoder sensitive to ocular activity. Models are fitted on the training session and evaluated once on the evaluation session, which yields 5126 epochs after rejection of 488 epochs (9.4%). EEGMMIDB [11, 12] provides 109 subjects; the left/right fist runs yield 19571 epochs, and three subjects with missing or truncated runs are excluded, leaving 106. Held-out runs of 72 to 116 trials make this decoder an instrument rather than a performance result. The SSVEP Benchmark [13] supplies the known-answer paradigm. Because its full target spacing is finer than the resolution of a two-second window, the calibration uses 0.417 over a coarser set of base frequencies (Section 4.1).

### 3.2 Decoder and token representation

Each subject receives its own decoder, a shallow convolutional network [14] trained with five-fold cross-validation on the training session and evaluated once on held-out data. The analysis operates on the token layer, which maps each patch of channels and time to a token vector *a*_*n*_ through a linear encoder. A sparse dictionary is fitted to the tokens of a single subject, so a feature means one atom of that subject’s dictionary, and nothing assumes that atom *i* of one subject corresponds to atom *i* of another. Competence bounds what can be measured and is therefore reported as a gate: bacc = 0.593 with *κ* = 0.456 in 2a, and bacc = 0.552 with *κ* = 0.104 in EEGMMIDB. A sanity decoder on 11 subjects reaches 0.610, with a direction-consistent effect in 8 (*p* = 0.0010).

### 3.3 Sparse dictionary

A TopK SAE [4] is fitted per subject with dictionary width 4096, 8 active atoms per token and 3000 steps, with decoder columns normalised during training. At *k* = 8 reconstruction is deliberately imperfect, with *R*^2^ = 0.888 in 2a, so atoms are coarse objects rather than near-copies of the input. At a larger *k* reconstruction approaches identity (*R*^2^ = 0.978) and atom-level statements become vacuous. This setting was fixed before any semantic analysis was performed.

### 3.4 Estimand: the removal of one atom

Let *µ*(*x*) denote the decision margin, defined as the logit of the true class minus the largest competing logit, and let *A*_*i*_ be the token positions at which atom *i* is active. Removing atom *i* zeroes its contribution *z*_*n,i*_*d*_*i*_ over *m* = 8 consecutive samples around each active position, where *d*_*i*_ is the decoder column of the atom.

The measured effect is

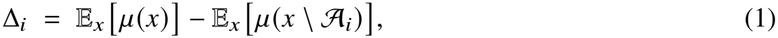

expressed in units of the per-subject standard deviation of *µ* on clean data. Removing 8 atoms over *m* samples each perturbs a small part of a single token, which keeps the perturbation within the range where a first-order expansion is meaningful and confines the conclusions to local ablation (Section 5). Joint effects apply the same estimator to *N* = 50 atoms. The set is chosen at random, by the first-order ranking of Section 3.5, by an oracle on the measured |Δ_*i*_ |, or by an anti-oracle that selects the weakest atoms.

### 3.5 First-order predictor

If ablating atom *i* subtracts *z*_*n,i*_*d*_*i*_ from *a*_*n*_, then to first order the margin changes by

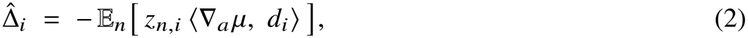

where ∇_*a*_ *µ* is the gradient of the margin with respect to token activations and is shared by all atoms of a subject. One forward and one backward pass therefore score every atom at a cost independent of dictionary width. Equation (2) is exact for a linear read-out and a linear encoder. The residual error arises from the nonlinearity between token layer and margin, and from ablating a window rather than a single position.

### 3.6 Semantic probes

Each atom receives a semantic score on two items, topography and frequency band, rated on a three-level scale (absent, partial, full) against a prediction fixed before the analysis. For hand motor imagery the decoder is expected to rely on the contralateral sensorimotor region, C3 for the right hand, C4 for the left hand and Cz for both feet, with modulation in the mu and beta bands [22]. Each item is evaluated on the weight side, where the direction *d*_*i*_ is projected onto the scalp through the encoder, and on the measured side, where the input gradient of the margin is averaged over the tokens in which the atom is active. An item scores full when both sides agree on the predicted region or band, partial when they agree on one, and absent otherwise. A permutation floor recomputes the rate after shuffling measured attributes across atoms, and a coverage-limited reading restricts the computation to atoms whose predicted and measured regions are both defined, since counting an unjudgeable atom as a disagreement depresses the rate. An item on response latency was discarded, because the token layer offers no weight-side counterpart to a latency.

### 3.7 Statistics

Agreement between a cheap score and a measured effect is summarized by the Spearman rank correlation [23],

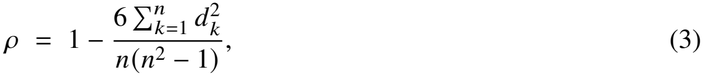

where *d*_*k*_ is the difference between the two ranks of atom *k*; it is computed per subject and summarized across subjects, never pooled. Two summaries describe a candidate reporting unit. One is the pass rate over the *K* registered cells,

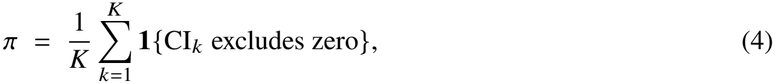

and the other is the fraction of an atom’s support that falls inside a region *R*,

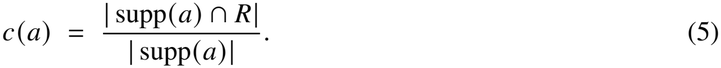

Bounds and orderings enter the argument only through these three quantities, and each of them follows from the definitions above. Comparisons use a paired permutation test, with *p* values reported in the corresponding artefact. Intervals are 95% percentile bootstrap intervals over 2000 resamples [24] that draw subjects rather than atoms, because atoms within a subject are not independent, and a cell is called stable only when its interval excludes zero. One overlap is deliberate. The criterion in (4) both defines the pass rate and labels a single cell stable, so a high *π* is a statement about that criterion rather than independent evidence for it. What the gate adds is the threshold 0.70, fixed before *π* was computed.

### 3.8 Gates and controls

Every claim is attached to a threshold fixed before the analysis, or it is not made; Table 1 lists the gates and their outcomes. The design rule is asymmetric, in that a gate which could only be passed by a positive result is not a gate, so each hypothesis carries a pre-specified negative branch that is reported as a result. For the third hypothesis that branch is the one that occurred. Three control families are used. Random-set controls ask whether a selector beats chance at the same set size. Permutation controls ask whether an agreement exceeds what the marginals imply. Surrogate decoders ask whether an effect could travel a non-neural pathway, by repeating the ablation with a decoder trained only on EOG channels or only on frontal channels. Every reported quantity is recomputed from the archived measurements when the article is built, and the build refuses to emit a value if its source has changed since the value was computed, so a stale number cannot survive an edit to the analysis.

**Table 1:**
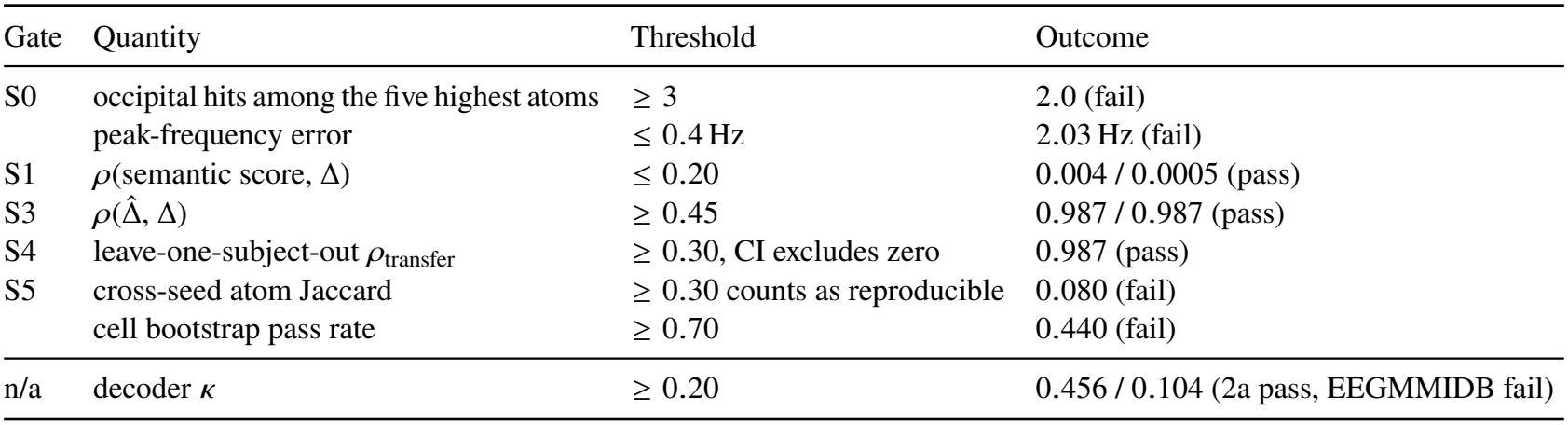
Pre-registered gates and outcomes. Thresholds were frozen before the corresponding analysis; gate S3 was fixed before the predictor was repaired.

| Gate | Quantity | Threshold | Outcome |
|---|---|---|---|
| S0 | occipital hits among the five highest atoms | ≥ 3 | 2.0 (fail) |
|  | peak-frequency error | ≤ 0.4 Hz | 2.03 Hz (fail) |
| S1 | *ρ*(semantic score, Δ) | ≤ 0.20 | 0.004 / 0.0005 (pass) |
| S3 | *ρ*(Δ̂, Δ) | ≥ 0.45 | 0.987 / 0.987 (pass) |
| S4 | leave-one-subject-out *ρ*<sub>transfer</sub> | ≥ 0.30, CI excludes zero | 0.987 (pass) |
| S5 | cross-seed atom Jaccard | ≥ 0.30 counts as reproducible | 0.080 (fail) |
|  | cell bootstrap pass rate | ≥ 0.70 | 0.440 (fail) |
| n/a | decoder *κ* | ≥ 0.20 | 0.456 / 0.104 (2a pass, EEGMMIDB fail) |

**Table 2:** Closure of the four questions; gate identifiers refer to Table 1. No question is settled by assertion, so no row of the evidence column is empty.

| Question | Objective | Method | Result | Evidence |
|---|---|---|---|---|
| Q1. Does the estimator recover a known causal feature? | Calibrate first | Single-atom and trial-level read-outs, injected source | 0.500 (chance); 0.995 at hit rate 0.90 | Fig. 1, gate S0 |
| Q2. Do semantic descriptions predict causal effects? | Test H1 | Pre-registered battery against measured ablation, per subject | *ρ* = 0.004 (2a), 0.0005 (EEGMMIDB) | Table 3, gate S1 |
| Q3. Can one backward pass replace the sweep? | Test H2 | Score against measured effect, leave-one-subject-out, set selection | *ρ* = 0.987, 0.987; slope 0.916; gain 0.052 against 0.056 | Fig. 3, gates S3 and S4 |
| Q4. Is there a unit that survives seed and subject change? | Test H3 | Cross-seed identity, cell bootstrap, map transfer | Jaccard 0.080; pass rate 0.440 against 0.70 | supplementary table, gate S5 |

## 4. Results

### 4.1 Calibration on a paradigm with a known answer

A causal audit is only as sound as its capacity to recover a cause that is known in advance. Frequency tagging supplies such a cause. The steady-state visual evoked potential is generated at the stimulation frequency over occipital cortex, so an atom that carries the decision must sit at an occipital site and must prefer the stimulation frequency [13]. Before any motor-imagery data were examined, one gate was fixed: at least 3 of the five highest-ranking atoms per class occipital, with preferred frequency within 0.4 Hz of the stimulation frequency.

The gate failed, and the failure localizes the defect. The decoder performs on this data (0.775 for the collapsed target set against a chance level of one in eight, with *R*^2^ = 0.977 reconstruction). Yet the median occipital hit count is 2.0 against a requirement of 3, and the median frequency error is 2.03 Hz against a tolerance of 0.4 Hz, so no class satisfies both items (0 of eight). The diagnosis is a mismatch between the quantity asked of an atom and the quantity an atom can answer. A single atom of a 4096-wide dictionary over tokens is, to a good approximation, a spatial filter. Its preference for a frequency resides in when it fires rather than in which direction it points, so scoring an atom by the frequency attached to its direction has a null expectation by construction. Injection confirms this reading. With a synthetic source at a known channel and frequency, the single-atom read-out sits at 0.500, exactly chance, whereas trial-level reconstruction of the same graded source reaches 0.999 at high signal-to-noise ratio and 0.946 at low ratio, with hit rate 0.910 against a null maximum of 0.550. An instrument that returns exactly chance is defective rather than negative, and the two cases are indistinguishable without a control of this kind.

After the repair the instrument recovers what it should. Injection into real background EEG and read-out at the trial level gives 0.995 at 0.90 hit rate and 0.00 false-alarm rate against a null maximum of 0.534 (*z* = 3.05), while the single-atom read-out remains at 0.500; the read-out, not the injection, is what changed. The background perturbation produced by injection has no detectable effect of its own (AUC = −0.003), so the recovered signal is the injected source rather than a global amplitude shift.

Two resolution floors constrain every later claim. With three electrodes the attainable direction cosine between recovered and true source lies between 0.323 and 0.463; with the full hemispheric electrode set it rises to the interval 0.764 to 0.769, against a permutation floor of 0.256 to 0.364 (Fig. 1). A three-electrode configuration therefore sits barely above noise while a hemispheric one sits far above it, and coverage does not improve with signal-to-noise ratio, which identifies the deficit as geometric rather than statistical. Accordingly, every rate reported in Sections 4.2 to 4.4 appears next to its permutation floor, and no unit is reported from a configuration below the resolution floor.

**Figure 1:**
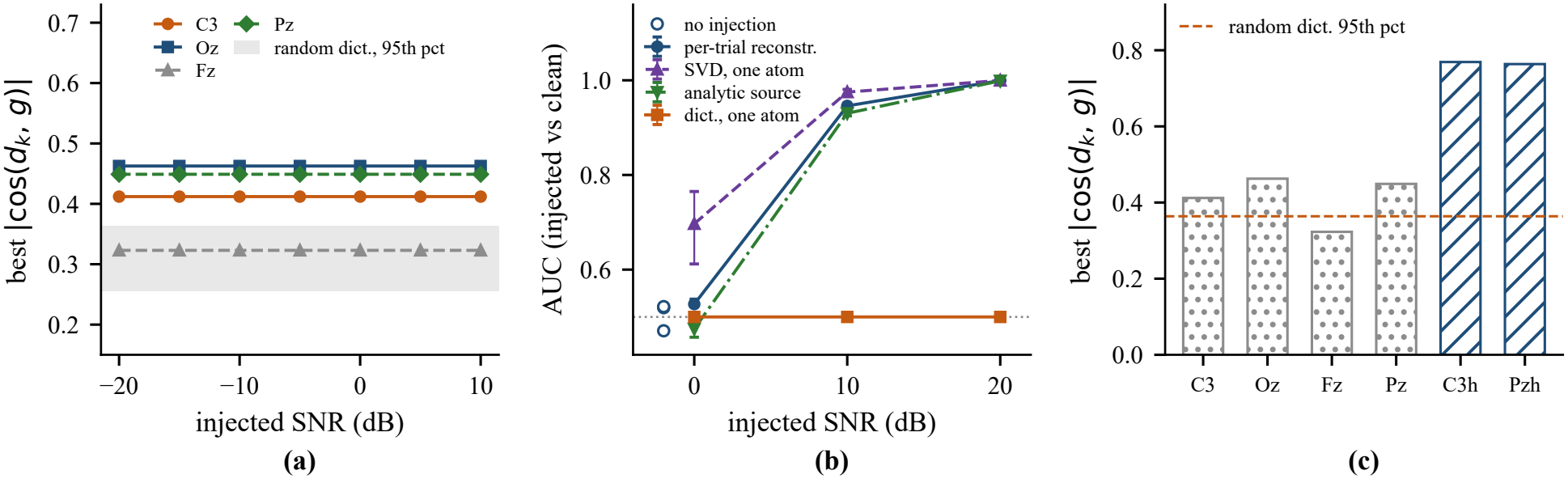
Instrument calibration. (a) Coverage of the recovered source direction against injected SNR for four electrode configurations; the grey band is the upper tail of the random-dictionary null, so coverage is governed by geometry and does not improve with SNR. (b) The same source scored by a per-atom statistic, which stays at chance at every SNR, and by trial-level reconstruction, which saturates; the open symbol marks the no-injection condition. (c) Coverage for three-electrode configurations (grey, dotted hatch) against hemispheric configurations (blue, hatched), with the permutation floor dashed.

### 4.2 Semantic descriptions do not predict causal effects

Fig. 2(a) and (b) shows, for each subject, the median ablation effect of atoms grouped by semantic score, and the three groups are indistinguishable. In 2a the group medians move in the wrong direction, with a rank correlation of *ρ* = 0.004 over nine subjects and a 95% interval of −0.030 to 0.032; at that sample size the estimate supports a statement about sign rather than about magnitude. In EEGMMIDB the highest-scoring group sits marginally above the others, while the per-subject correlation remains at *ρ* = 0.0005 ± 0.035, with 0 of 106 subjects exceeding |*ρ*| = 0.20. The gate required the correlation to stay below 0.20 in absolute value, and it is passed with a margin of two orders of magnitude. Dispersion is as informative as the mean here, since the statement concerns a population of subjects rather than every subject.

**Figure 2:**
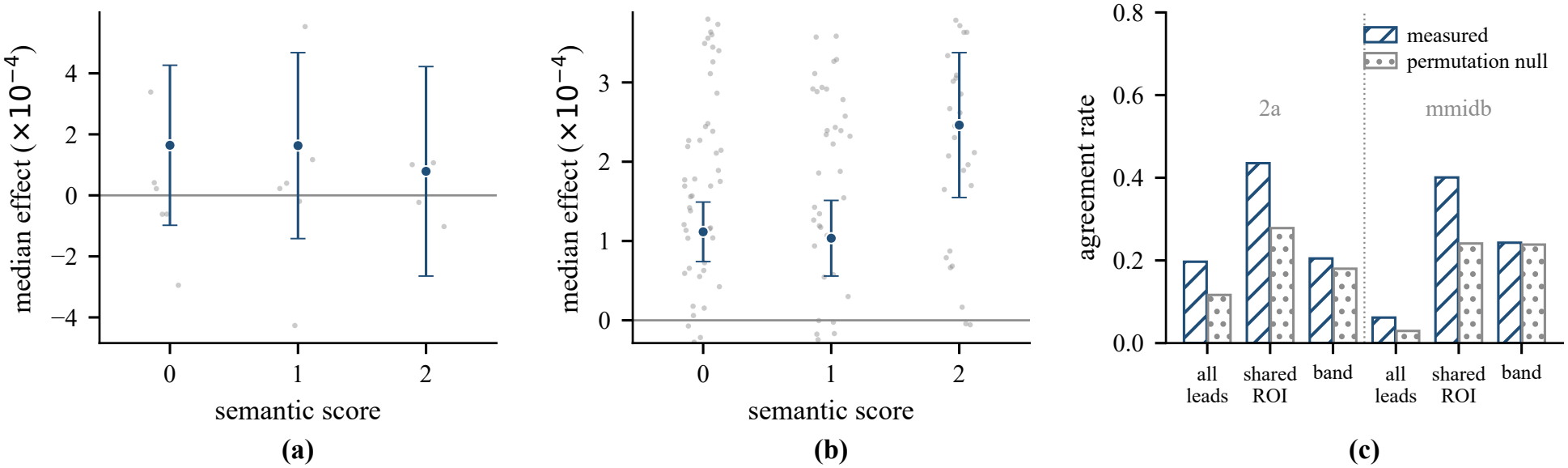
Semantic score against causal effect. (a) BCI IV-2a and (b) EEGMMIDB: per-subject median ablation effect against semantic score; dots are subjects, the filled marker is the group mean, bars span one standard error of the mean and the grey line marks a null effect. (c) Agreement between the predicted and the measured attribute for the all-channel, coverage-limited and band readings, against the permutation null; only the coverage-limited topography rate clears its null.

Table 3 separates the two questions that a semantic battery conflates. The first is whether the probes recover anything. For topography they do. Within the atoms whose predicted and measured regions are both defined, agreement is 0.435 against a floor of 0.278 in 2a, a difference of 0.157, and 0.401 against a floor of 0.241 in EEGMMIDB, a difference of 0.160. The signal is weak but reproducible. The second question is whether the probes order atoms by causal weight, and they do not. The all-channel rates of 0.197 and 0.062 against floors of 0.116 and 0.029 make the same point from the other side, since most atoms are not judgeable, most electrodes falling outside the five regions of interest.

**Table 3:** Semantic probes on both datasets. Rates are measured-side against predicted-side matches, and the floor is the same statistic after shuffling the measured attribute across atoms. The coverage-limited reading restricts the computation to atoms whose predicted and measured regions are both defined, which is why the all-channel rates are much lower. The band item is reported for completeness and not as evidence of agreement.

| Quantity | BCI IV-2a | EEGMMIDB |
|---|---|---|
| *ρ*(semantic score, effect) | 0.004 | 0.0005 |
| dispersion across subjects | n/a | ±0.035 |
| Topography, all channels (floor) | 0.197 (0.116) | 0.062 (0.029) |
| Topography, coverage-limited (floor) | 0.435 (0.278) | 0.401 (0.241) |
| Band (floor) | 0.205 (0.180) | 0.243 (0.238) |
| Measured peak frequency, median | n/a | 1.6 Hz |
| Predicted peak frequency, median | n/a | 12.0 Hz |
| Atoms whose measured peak is in delta | 84.8% | 97.9% |

The band item cannot be read as evidence of agreement, and the reason is instructive. Its measured side is the peak of the input gradient, which is dominated by the inverse-frequency spectrum; that peak falls in the delta band for 97.9% of atoms in EEGMMIDB and 84.8% in 2a, with a median measured peak of 1.6 Hz against a predicted 12.0 Hz. When one side is almost always delta, the agreement rate is fixed by how often the other side is delta as well, and the permutation floor rises to meet the observation (0.243 against 0.238). The item is retained because it is the one a practitioner would use, and because its degeneration is itself informative about naming from the weight side.

Artefact mediation sets the interpretive limit. In 2a a decoder trained on the three EOG channels alone reaches *κ* = 0.387 against *κ* = 0.456 for the full montage, and regressing ocular variance out does not reduce competence (0.467). Ocular activity is therefore also sufficient, and an account that leaves it unmeasured has not distinguished a neural from an ocular explanation.

Taken with the tabulated probe values in the supplementary material, Table 3 supports one statement and excludes a stronger one. A physiological name attached to an atom carries no information about whether removing that atom changes the decision, in our data essentially none at all, with *ρ* = 0.004 and 0.0005. The stronger statement, that physiology-named features are therefore not physiological, is unsupported: the topography item clears its floor by 0.157 and 0.160 within the covered region, so the dictionary does encode spatial structure that matches the textbook prediction. What fails is the inference from description to function.

### 4.3 A first-order screen that transfers across subjects

Equation (2) predicts the effect of removing an atom from a single backward pass, and against the measured effects it is almost exact (Fig. 3(a)). The rank correlation is *ρ* = 0.987 in 2a, with a 95% interval of 0.984 to 0.990 and all nine subjects above the gate of 0.45, and *ρ* = 0.987 in EEGMMIDB, with an interval of 0.986 to 0.988 and a weakest subject at 0.944. The per-subject slope of measured on predicted effect is 0.917, so the predictor orders atoms correctly and is calibrated in magnitude, under-predicting by a small and approximately constant factor consistent with the first-order truncation.

**Figure 3:**
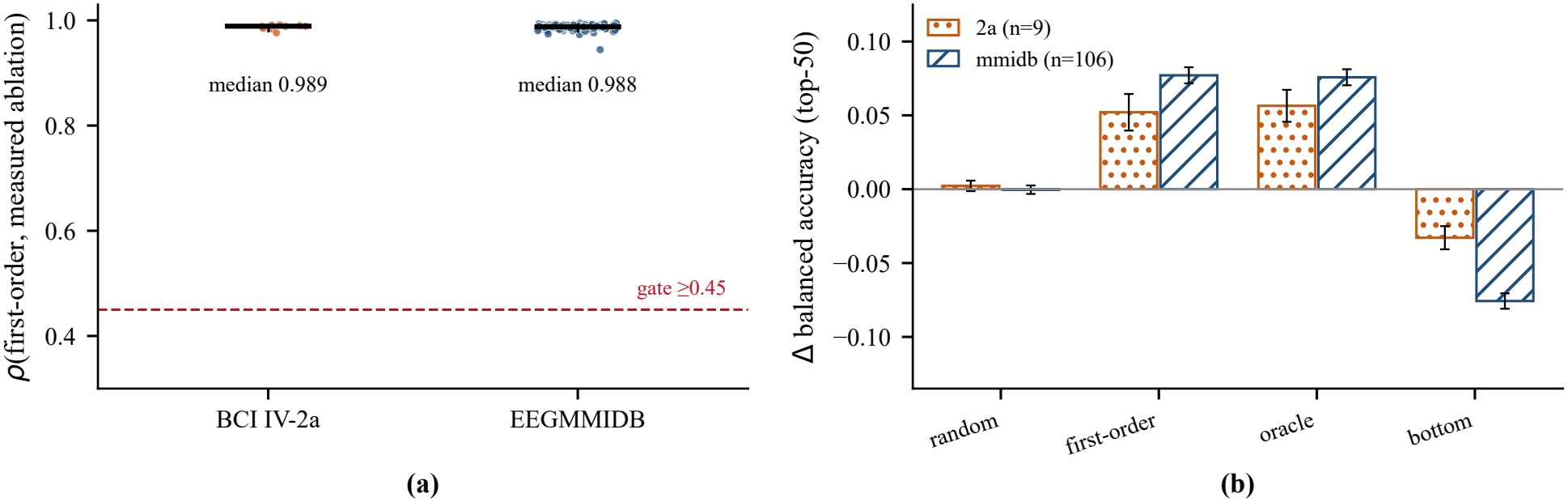
The first-order predictor. (a) Per-subject Spearman correlation between predicted and measured single-atom effects; dots are subjects, the vertical bar spans the fifth to ninety-fifth percentile, the horizontal bar is the median and the dashed line is the pre-registered gate. (b) Joint effect of 50-atom sets selected by four rules, as the change in balanced accuracy when the set is ablated; bars are means over subjects and whiskers span one standard error of the mean. The first-order rule matches the oracle, and the anti-oracle is negative, as it must be if the estimator measures what it claims.

Fig. 3(b) and Table 4 address the operational question. If the top 50 atoms selected by a rule are ablated jointly, how far does the decision move? In 2a the first-order rule moves balanced accuracy by 0.052, against 0.056 for the oracle and 0.002 for random selection; in EEGMMIDB the corresponding values are 0.077 and 0.076 against −0.000. Contribution magnitude (0.002) and selectivity (0.015) are indistinguishable from random, and the rank correlations agree (*ρ* = −0.023 and −0.003). The anti-oracle is negative (−0.033), which is the decisive check, since an estimator that cannot lose when it is deliberately misdirected is not measuring the effect. What the predictor does not do is surpass the oracle; the residual is the nonlinear part that a first-order term cannot represent.

**Table 4:**
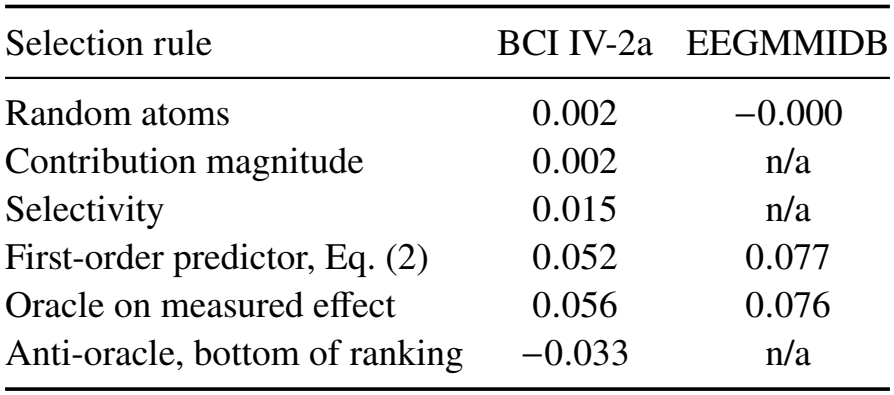
Joint ablation of 50-atom sets, as the change in balanced accuracy averaged over subjects; a positive value means that the ablation impaired the decoder. The oracle ranks atoms by measured effect, is unavailable in practice, and bounds what any selector can achieve. Contribution and selectivity are the dictionary statistics most often used as causal proxies, and both sit at the random level.

| Selection rule | BCI IV-2a | EEGMMIDB |
|---|---|---|
| Random atoms | 0.002 | −0.000 |
| Contribution magnitude | 0.002 | n/a |
| Selectivity | 0.015 | n/a |
| First-order predictor, Eq. (2) | 0.052 | 0.077 |
| Oracle on measured effect | 0.056 | 0.076 |
| Anti-oracle, bottom of ranking | −0.033 | n/a |

Cross-subject transfer is the second gate, requiring *ρ*_transfer_ ≥ 0.30 with an interval that excludes zero. Fitting on all but one subject and predicting the held-out subject gives *ρ* = 0.988 with a lower bound of 0.985 in 2a, and 0.987 in EEGMMIDB, at a shared slope of 0.916. What this does not establish is that atoms correspond across subjects. A calibration that uses several features per atom reaches 0.987, while the single-feature score alone reaches 0.987, the same value to four decimal places; the gate therefore tests calibration and not unit identity, and the latter is tested in Section 4.4, where it fails.

The screen also does not depend on decoder strength. If the predictor merely restated decoder confidence, its agreement with the measured effect would track competence, and it does not: the correlation between per-subject *ρ* and per-subject *κ* is 0.066. The screen can therefore be applied to a weak decoder without first establishing that the decoder is strong. That matters because the decoders which most need auditing are often the weak ones.

### 4.4 No reportable unit

A screening table becomes actionable only when it points at something a reader can name, whether a lead, a band, a cell of the channel and frequency grid, or a stable feature index. A unit is reportable if it survives retraining, survives resampling of the trials, and denotes the same object in another subject. All three properties are tested and all three fail; the values, together with the split-half ceilings that bound any grouping at this trial budget, are given in the supplementary material.

#### Identity

Retraining on the same subject with a different seed reproduces 0.080 of an atom’s support, against 0.139 with the seed held fixed. The within-seed value is itself below one, so the cross-seed figure has to be read against that ceiling: stochastic training does not reproduce even its own features exactly. An atom index is therefore not a name that can be quoted, and a claim that atom *i* carries the left-hand decision is unfalsifiable in the sense that matters, because no one can locate that atom again.

#### Stability

A coarser unit might be the fraction of atoms in a cell of the channel and band grid that carry the decision, a quantity that would not depend on atom identity. Bootstrapping the test trials with *B* = 2000 resamples and taking the top 10 cells per subject, the median fraction of resamples in which at least eight of those ten cells are recovered is 0.440 ± 0.237, against a report line of 0.70. Doubling the number of atoms ablated per cell raises the rate to 0.520, and pooling single-atom effects gives 0.496, which locates the limit in trial signal-to-noise ratio rather than in the grouping. Split-half reliability confirms this reading, since it does not rise as the grid is coarsened (0.395 at cell level, 0.523 at lead level and 0.460 at band level); reliability is capped by the number of trials, which coarsening leaves unchanged.

#### Correspondence

Averaged over subject pairs, the correlation between cell maps is 0.041 against a permutation null of −0.002, while the within-subject split-half reliability of the same map is 0.395, so the map is measurable but not shared. Ranking cells by their top atoms appears to transfer at 0.323 against a null of 0.421, and the observation falls below the null; this is a cell-size artefact, because the within-cell maximum grows with the number of atoms in the cell and cell sizes are shared across subjects. Those statistics are recorded only to mark them as artefacts.

The conclusion is negative and is stated in the form the argument can carry. For this decoder family, this dictionary and this trial budget, the reportable object is the relation between score and effect, and nothing finer. Where a unit is required, as it is for clinical translation, the route is to reduce trial noise rather than to regroup what is already present.

## 5. Discussion

### 5.1 What a screening table can and cannot contain

The relation that the data support is a calibration from a cheap score to an expensive effect. For each subject one computes 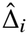 for all atoms in a single backward pass, ablates the top 50, and reports the resulting change in balanced accuracy. Such a screen ranks atoms well (*ρ* = 0.987), is calibrated in magnitude (slope 0.916), does not depend on decoder strength (*ρ* against *κ* of 0.066), and recovers most of what an oracle would (0.052 against 0.056). What it cannot do is assign the selected atoms to a physiological population, because the atoms have no stable identity. A reader told that a feature encodes a contralateral mu desynchronisation will infer that the decoder uses it. The present results make that inference unwarranted at the level of the individual feature, and reporting the agreement rate alongside the correlation is what prevents the misreading.

### 5.2 Artefact mediation as a standard control

The 2a result places the sharpest constraint on interpretation. A decoder that sees only the three EOG channels reaches *κ* = 0.387 against 0.456 for the full montage. This does not make the motor-imagery decoder an artefact detector, since regressing ocular variance out leaves competence essentially unchanged (0.467), but it does establish that ocular activity is also sufficient and that a feature-level claim which fails to separate the two is underdetermined. The surrogate control used here is deliberately conservative. Of the trials that the top atoms flip, the ocular decoder reproduces the direction in 0.256 and the frontal decoder in 0.419, with 2 and 5 of 9 subjects above their own nulls, so the control neither clears nor convicts the neural account. Its value lies in making the ambiguity visible, and the same comparison run with a decoder trained on EOG channels would remove a large class of over-claims at negligible cost.

### 5.3 Limitations

#### Scope

The conditions under which (2) is accurate are given rather than tested, namely a shallow convolutional decoder with a linear per-token encoder and a local ablation of *k* = 8 atoms over *m* = 8 samples each. Whole-feature or whole-trial ablations, deeper networks and nonlinear read-outs would each require the relation to be re-measured, and no claim is made here that gradient attribution is generally faithful in EEG.

#### Decoder strength

The EEGMMIDB decoder is weak by construction (bacc = 0.552, *κ* = 0.104, and only a minority of subjects clear *κ* = 0.20), because two held-out runs of 72 to 116 trials leave little data for training. Its accuracy is used as an instrument reading and never as an estimate of decoding ability, and it is never compared with the 2a value of 0.593. That the first-order relation does not depend on competence (0.066) is what makes this acceptable, and it is not a licence to read the decoder as strong. A wider protocol with six runs, leave-one-out and four classes gives *κ* values that are statistically indistinguishable from one another (0.130, 0.113 and 0.124 on 30 subjects).

#### No unit is reported

Cross-seed identity is 0.080, cross-subject correspondence is 0.041, and the bootstrap pass rate is 0.440 against a line of 0.70. The dose response and the flat grain scan reported in the supplementary material locate the limit in trial noise rather than in the grouping, so no statement of the form that a given lead and band carry the decision is made.

#### The semantic probes bound rather than support

Topography agrees in 0.435 and 0.401 of judgeable atoms against floors of 0.278 and 0.241 and cannot be evaluated outside the covered region, and the band item is degenerate, so its agreement rate is a property of the marginal distribution of the predictions. The analysis therefore supplies an upper bound on agreement rather than a positive result.

#### Data and ethics

All analyses use public datasets [10–13]. No participants were recruited and no ethics approval was required. Three EEGMMIDB subjects were excluded for incomplete or truncated runs, as a data-integrity exclusion rather than a quality filter.

## 6. Conclusion

The question examined here is whether a physiological name attached to a sparse-autoencoder feature predicts whether removing that feature changes the decision of an EEG decoder. On two public motor-imagery datasets, with a pre-registered semantic battery and a calibrated ablation instrument, it does not. The rank correlation between semantic score and causal effect is 0.004 over nine subjects and 0.0005 ± 0.035 over 106, and the one item that carries signal, topography, carries it as an agreement rate rather than as an ordering. What does predict the effect is the first-order term of the decision margin, available from one backward pass. It reproduces the measured effect at *ρ* = 0.987 and 0.987, transfers across subjects with slope 0.916, and as a selector moves balanced accuracy by 0.052 against 0.056 for an oracle. What does not survive is any finer object. Atoms do not reproduce across seeds (0.080), cells do not survive resampling (0.440 against 0.70), and cell maps do not correspond across subjects (0.041).

The conclusion is therefore narrow and, in this setting, usable. The relation travels and the units do not. A screening table built on the relation is deployable. A physiological attribution attached to a specific feature is not, and reporting the two together, agreement rate beside rank correlation and description beside effect, would make the difference visible to readers who currently have no reason to suspect that it exists.

## Declarations

### Data availability

The code and the archived measurements that reproduce every reported quantity, together with the frozen gate definitions, will be released publicly on publication. Raw recordings are public and are cited in Section 3, the recomputation protocol is set out in the supplementary material, and no restricted or identifiable data were used, so no ethical approval was required.

## Acknowledgment

The authors thank the organisers of BCI Competition IV and the providers of the EEGMMIDB and SSVEP Benchmark records.

