## Supplemental Materials for "A Calibrated Causal Audit of Sparse Autoencoder Features in EEG Decoders"

### 1. Artefact mediation in BCI IV-2a

Table S1 reports the artefact check on BCI IV-2a. The upper block gives decoder competence under four input sets, and the lower block gives the replication of the ablation effect through a surrogate pathway, that is, the fraction of trials whose decision the top 50 atoms flip when a surrogate decoder also pushes towards the same class.

**Table S1:** Artifact mediation in BCI IV-2a. Upper block: decoder competence under different input sets. Lower block: replication of the ablation effect through a surrogate pathway, that is, the fraction of trials whose decision the top 50 atoms flip that a surrogate decoder also pushes towards the same class, with the number of subjects whose rate exceeds their own permutation null. Neither pathway replicates the effect in a majority of subjects, so neither a purely ocular nor a purely frontal account is supported; the check does not clear the neural account either, which is why no physiological attribution is made.

| Quantity | Value | Subjects above null |
| --- | --- | --- |
| Full montage, $\kappa$ | 0.456 | n/a |
| EOG channels only, $\kappa$ | 0.387 | n/a |
| After EOG regression, $\kappa$ | 0.467 | n/a |
| Permuted labels, $\kappa$ | 0.000 | n/a |
| Effect replication, ocular pathway | 0.256 | 2 of 9 |
| Effect replication, frontal pathway | 0.419 | 5 of 9 |

### 2. The recomputation protocol

Every quantitative sentence in the main text is generated rather than transcribed. The mechanism is small and worth describing, because the failure it prevents is common: a number computed once, pasted into a draft, and left behind when the analysis is re-run.

**Registration** Each reported quantity is held as an entry that records four items, the statement it supports, the location at which that statement appears, the archived measurement from which it is computed, and the expression that evaluates it against that measurement. At build time every expression is evaluated and every archived measurement is fingerprinted, after which the values are written into the text as named quantities. Because the article cites those names and never a typed numeral, a value in the text cannot diverge from the value derived from the archive. The registry currently holds 193 entries, of which 129 are main-text quantities and 0 are hand-entered literals, the last figure being required to vanish.

**Eleven consistency tests** The build is gated, and the gates are adversarial rather than cosmetic:

1. structure: unique keys, required fields, no literal for a main-text quantity;
2. evaluation: every expression evaluates to a finite value;
3. bounds: every value lies inside a declared range, so a correlation cannot exceed one;
4. provenance: every entry names at least one archived measurement;
5. freshness: each measurement is fingerprinted, and an edit to a result invalidates the article;
6. determinism: two builds of the same registry produce the same manifest fingerprint;
7. data corruption: changing a value in the upstream measurement must change the corresponding derived value, which demonstrates the binding rather than asserting it;

8. product corruption: a value edited by hand after the build must be detected;

9. no hand-entry: literals are counted and must be zero;

10. raw integrity: every raw recording is present with its recorded size, and optionally with a recorded fingerprint;

11. text audit: every named quantity cited in the text must be defined, and any digit that appears outside a named quantity, a citation key, a reference label or a declared notation is a build failure.

**What the protocol does and does not establish** It guarantees that text and measurements agree and that a change to a measurement propagates. It does not guarantee that the estimator is correct, which is the task of the calibration and of the pre-registered gates. The two corruption tests, items seven and eight, are the part worth keeping if only one part could be kept, since they distinguish a registry from a spreadsheet.

**Archived measurements** Per-subject records for every experiment, including the per-atom predicted and measured effects used in Figs. 2 and 3, are archived with fixed seeds and deterministic kernels, so a repeated analysis reproduces the same values exactly. The figures are drawn from the same registry entries as the text, so a figure and the sentence describing it cannot disagree.

### 3. Reporting units: values and ceilings

Table S2 lists the three properties a reporting unit would need, with the split-half ceilings that bound what any grouping can achieve at this trial budget. Fig. S1 shows the same quantities.

**Table S2:** The three properties a reporting unit would need, and their measured values. *Reproducible* compares the support of the same atom index after retraining on the same subject. *Stable* is the fraction of bootstrap resamples in which the reported set of cells is recovered, against the pre-registered report line and the permutation null. *Corresponding* is the mean cross-subject rank correlation of the cell map against a within-subject permutation null. The split-half columns are ceilings on what any grouping can achieve with this much data.

| Property | Statistic | Value | Reference |
|---|---|---|---|
| Reproducible | atom Jaccard, cross-seed | 0.080 | 0.139 within seed |
| Stable | cell bootstrap pass rate | 0.440 | line 0.70; null 0.298 |
| | with twice the dose | 0.520 | n/a |
| | pooled single-atom reading | 0.496 | n/a |
| Corresponding | mean cell-map $\rho$, cross-subject | 0.041 | null $-0.002$ |
| | cell split-half ceiling | 0.395 | n/a |
| | lead-level split-half | 0.523 | n/a |
| | band-level split-half | 0.460 | n/a |

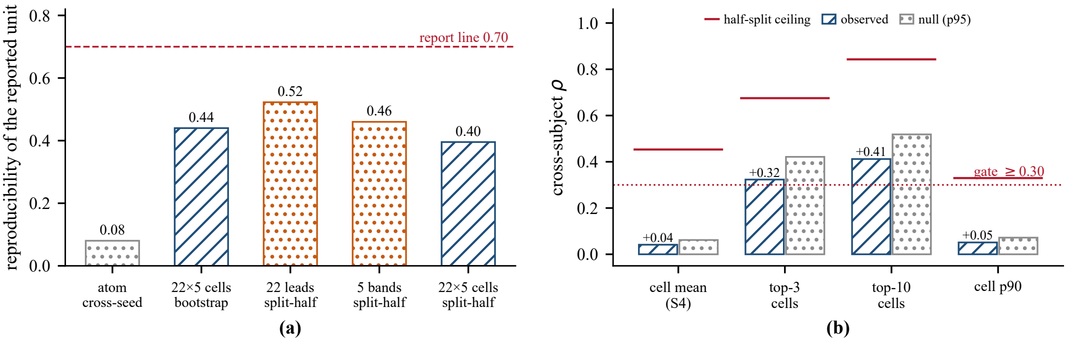


**Figure S1:** Why no unit is reported. (a) Stability of the candidate units at five granularities, with the pre-registered report line. The atom level is measured by cross-seed identity, the cell level by bootstrap recovery of the reported set, and the split-half columns are ceilings on what any grouping can achieve at this trial budget; nothing reaches the line. (b) Cross-subject correlation of the cell map for three summary statistics, against their within-subject permutation nulls (open bars) and the split-half ceiling (dashed line). The two statistics that appear to transfer do so below their nulls, which identifies them as cell-size artefacts.
